# Generative AI models imprint signatures on protein sequences

**DOI:** 10.64898/2026.12.18.774794

**Authors:** Zhuo Chen, Yuxin He, Chungong Yu, Shuaicheng Li, Ming Li, Dongbo Bu

## Abstract

As AI-designed proteins increasingly enter biological research, tracing their origins is vital for provenance transparency, reliable data reuse and biosecurity oversight, yet how much origin information persists in amino-acid sequences alone remains unclear. Here we use protein language model representations to investigate sequence-based detection and source attribution across 30 generators. Under the original generation settings, our detectors distinguish AI-generated from natural proteins with a mean AUROC of 0.968 across generators excluded from training. Detection remains strong after matching sequences for length and ten statistical properties, and AI-origin signals persist in experimentally supported designs. Source attribution achieves 78.96% balanced accuracy among known generators. Even with identical natural backbones, generators produce distinguishable sequences. Patterns of source attribution errors further reveal how detection performance transfers across generative models. Together, these findings provide sequence-level evidence and an evaluation framework for traceable biological research in the generative AI era.

## Introduction

Generative artificial intelligence (AI) can now design proteins that catalyse chemical reactions or bind to specific targets ^1;2^. As AI-designed proteins enter public databases, the scientific literature and experimental workflows, tracing their origins is becoming increasingly important ^3^. When provenance is unclear, the inadvertent mixing of natural and generated sequences may confound evolutionary and comparative analyses, affect the training and evaluation of downstream models and complicate biosecurity screening ^4^. An intuitive place to look for clues to a protein’s origin is the protein itself. In learning the underlying principles of natural protein sequences and structures, generative models may leave distinctive signatures of their own in the proteins they design. Can we detect these signatures from amino acid sequences alone to determine whether a protein was generated by AI, or even identify the model that generated it?

Protein provenance can be traced through generation records, metadata or active watermarking techniques such as SynthID-Bio ^3^. These approaches rely on the prior recording and preservation of provenance information or the deliberate embedding of identifiable markers. For proteins lacking both provenance records and pre-embedded watermarks, sequence features arising from the generation process itself may offer an alternative means of tracing their origins. In a supplementary analysis, a study focused on detecting AI-generated DNA used attention statistics to distinguish natural protein sequences from those produced by three protein generators ^5^. Cross-model comparisons have also revealed differences in amino acid composition and other sequence properties among proteins generated by different models ^6^. In the context of protein binder design, Chang et al. used NatFilter to distinguish designed from natural sequences and investigated both the transferability of detection across three design pipelines and source attribution among these pipelines ^7^. Although these studies provide initial evidence for sequence-based provenance inference, previous investigations of source discrimination have largely focused on a limited number of generators or specific protein design tasks. Do models that differ in their generative mechanisms, design tasks and inference settings leave shared sequence signatures that enable detection across models? Beyond these commonalities, do their outputs retain sufficiently distinctive features to reveal their specific origins? As generative models continue to evolve, verifying whether a sequence originates from a candidate generator unseen during training presents a further challenge for protein provenance inference.

Here we systematically investigate the detection and source attribution of AI-generated proteins from amino acid sequences alone using a unified evaluation framework. Our study encompasses 30 protein generative models or model versions spanning three major paradigms of protein generation: sequence generation, structure-conditioned sequence design and joint sequence–structure generation. Using protein language model representations, we effectively distinguish AI-generated from natural proteins, and this capability generalizes to generators excluded from detector training. Even when different models design sequences for the same natural protein backbones, we can identify the generating model from sequence alone. For candidate generators unseen during training, we further show that a small set of reference sequences can support verification of whether a query sequence originated from a given candidate. To better understand these provenance signals, we examine how generated and natural proteins differ in their sequence properties and how these differences vary with generation settings. We also detect signatures of AI generation in published protein designs that have undergone screening and received experimental support for binding, soluble expression or structure. Together, these findings reveal sequence differences between generated and natural proteins that are detectable across models, alongside distinctive features that support attribution to individual generators. Our study characterizes the capabilities and limits of sequence-based provenance inference across diverse generative models and provides empirical evidence and an evaluation framework for its use as a complement to generation records and active watermarking.

## Results

### AI-generated proteins share detectable sequence signatures across generative models

To determine whether AI-generated proteins can be distinguished from natural proteins by amino acid sequence alone, we assembled a benchmark spanning 30 protein generators, covering unconditional and conditional sequence generation, structure-conditioned sequence design and joint sequence–structure generation. Across all experiments, we analysed more than 580,000 distinct AI-generated protein sequences, with approximately 75,000 natural protein sequences serving as references.

We extracted residue-level representations using the frozen protein language model ESM-C 6B ^8;9^ and applied mean pooling to obtain sequence-level representations. We then trained a simple feedforward classifier on these representations to distinguish AI-generated from natural proteins (Fig. 1a). Under each generator’s original inference settings (the historical policy), the detector achieved a mean area under the receiver operating characteristic curve (AUROC) of 0.974 across generators represented in training. To assess whether detection generalized to unseen generators, we divided the 30 generators into five groups, holding out each group in turn exclusively for testing and using the remaining groups for detector training and model selection. Mean AUROC remained high at 0.968 across held-out generators, exceeding 0.90 for 29 of the 30 generators (Fig. 1b). At thresholds calibrated to target a 5% false-positive rate on natural sequences, the mean detection rate was 84.37% (95% confidence interval (CI), 83.77–84.99%), with an observed false-positive rate of 4.70% (Fig. 1c). These results indicate that AI-generated proteins carry sequence signatures that are recognizable across generative models.

**Figure 1.**
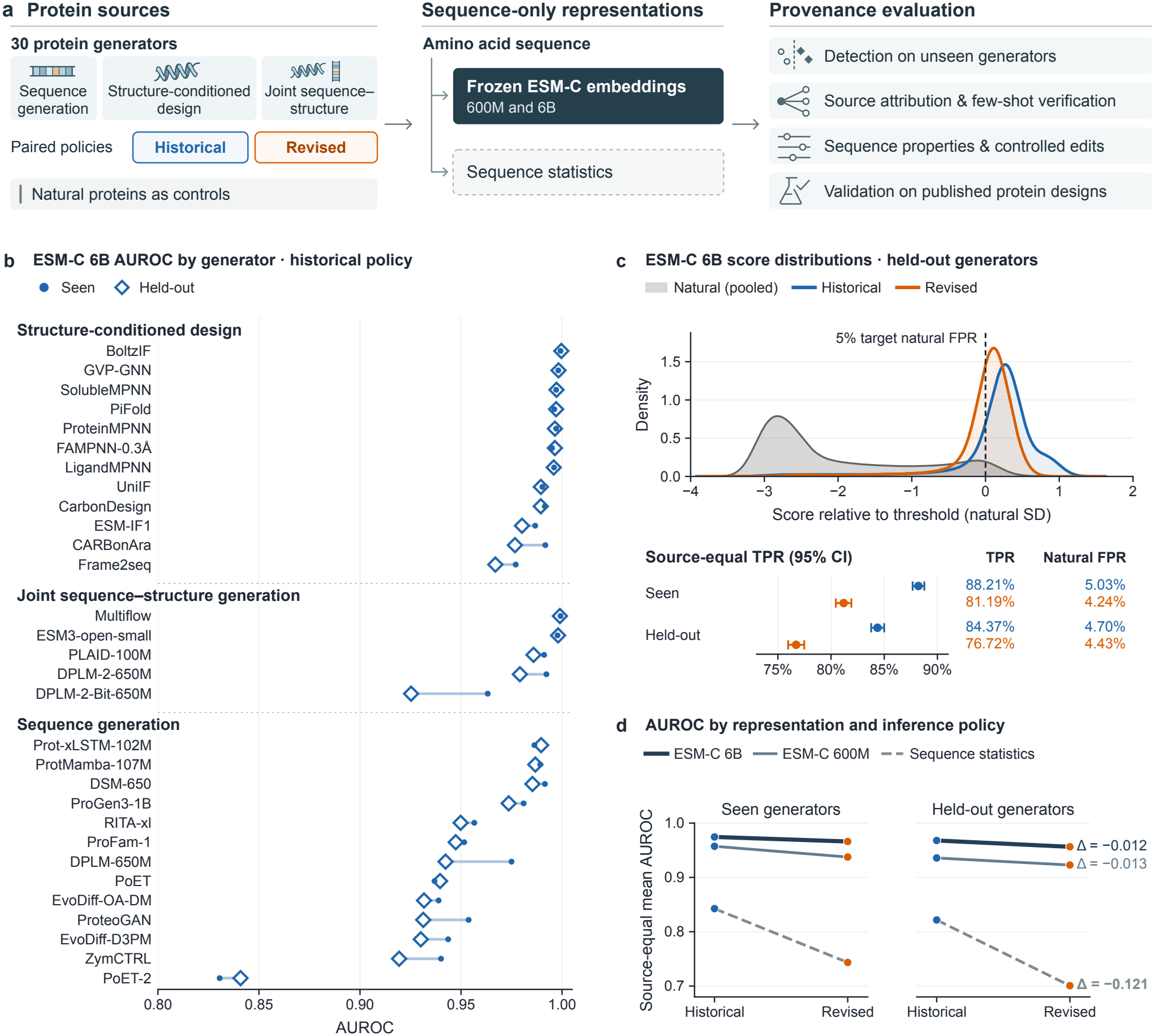
Detection of generated proteins under two inference policies. **a**, Study overview. Detectors distinguished outputs of 30 generators from natural proteins using sequences alone. The historical policy retained each generator’s settings. The revised policy used a sampling temperature of 1 where applicable and reduced sampling constraints and candidate filtering. We trained, calibrated and tested detectors separately under each policy. The schematic includes controlled edits in the broader study. Here we report policy comparisons and sequence matching (Fig. 4). **b**, Area under the receiver operating characteristic curve (AUROC) for ESM-C 6B under the historical policy. Circles denote seen generators. Diamonds denote generators excluded from training and model selection in one of five folds. Within each task, generators are ordered by decreasing held-out AUROC. **c**, Top, held-out ESM-C 6B scores centred on each detector’s threshold (zero) and scaled by the weighted standard deviation of its natural test scores. Blue and orange indicate historical and revised policies. Grey pools natural controls equally across policies. Bottom, true-positive rates (TPR) and observed natural false-positive rates (FPR) for seen and held-out generators. We used 2,000 natural sequences to calibrate thresholds for a 5% FPR and 6,840 others to measure FPR. Bars show 95% confidence intervals for TPR from 2,000 grouped bootstrap replicates with detectors and thresholds fixed. **d**, Mean AUROC for seen (left) and held-out (right) generators. The dashed line denotes the baseline using length, 13 properties and missingness indicators. Solid lines denote the two ESM-C representations. Δ is revised minus historical AUROC. In **b–d**, sampling groups contributed equally within sources. We averaged metrics over three training seeds, then equally across generators.

Protein generators commonly employ low-temperature sampling, probability truncation or candidate filtering during inference. These operations may alter the statistical properties of generated sequences and amplify their differences from natural proteins. How much of the observed detectability arises from these inference choices? To address this question, we adjusted the inference settings of each generator while keeping model weights and conditioning inputs fixed. Under this revised policy, we set the effective temperature to *T* = 1 at applicable sampling steps and reduced additional sampling constraints and candidate filtering. We trained and evaluated detectors separately on sequences generated under each policy. Under the revised policy, mean AUROC reached 0.966 for seen generators and 0.956 for held-out generators, exceeding 0.90 for 27 of the 30 held-out generators. The mean detection rate across held-out generators was 76.72% (95% CI, 75.97–77.48%), with an observed false-positive rate of 4.43% (Fig. 1c,d). These findings indicate that additional sampling and filtering operations can amplify sequence signatures of AI generation. Yet even when these operations were substantially reduced, AI-generated proteins remained readily distinguishable from natural proteins across unseen generators.

How strongly does the discriminative power of conventional sequence statistics depend on sampling and filtering strategies? We compared detectors based on protein language model representations with a classifier trained on conventional sequence features, including sequence length, amino acid composition, compositional diversity and sequence repetition. Across held-out generators, reducing additional sampling constraints and candidate filtering lowered the mean AUROC of the statistical classifier from 0.822 to 0.701. By comparison, mean AUROC declined from 0.936 to 0.923 for ESM-C 600M and from 0.968 to 0.956 for ESM-C 6B. In both cases, the decline was only about one-tenth of that observed for the statistical classifier (Fig. 1d). These results suggest that sampling and filtering strategies may have substantially amplified some of the previously reported differences in sequence statistics between AI-generated and natural proteins ^6^. Protein language models capture signatures of AI generation that conventional sequence statistics only partially reflect, and detectors based on their representations exhibit more stable AUROCs across the two inference policies when evaluated on unseen generators.

### Source attribution among known generators and few-shot verification of unseen generators

Amino acid sequences alone allowed us to distinguish AI-generated proteins from natural proteins. Could they also reveal which model generated a given sequence? To address this question, we trained a multiclass classifier on ESM-C sequence representations, using generator identity as the class label. Under each generator’s original inference settings, the classifier achieved a macro-averaged AUROC of 0.991 and a balanced accuracy of 78.96% across 30 known generators. Further analysis revealed that attribution errors were concentrated among a small number of generator pairs. Of the 435 possible pairs, only 18 had a mean AUROC below 0.95 across the two directions of comparison, yet these pairs accounted for half of all attribution errors (Fig. 2a).

**Figure 2.**
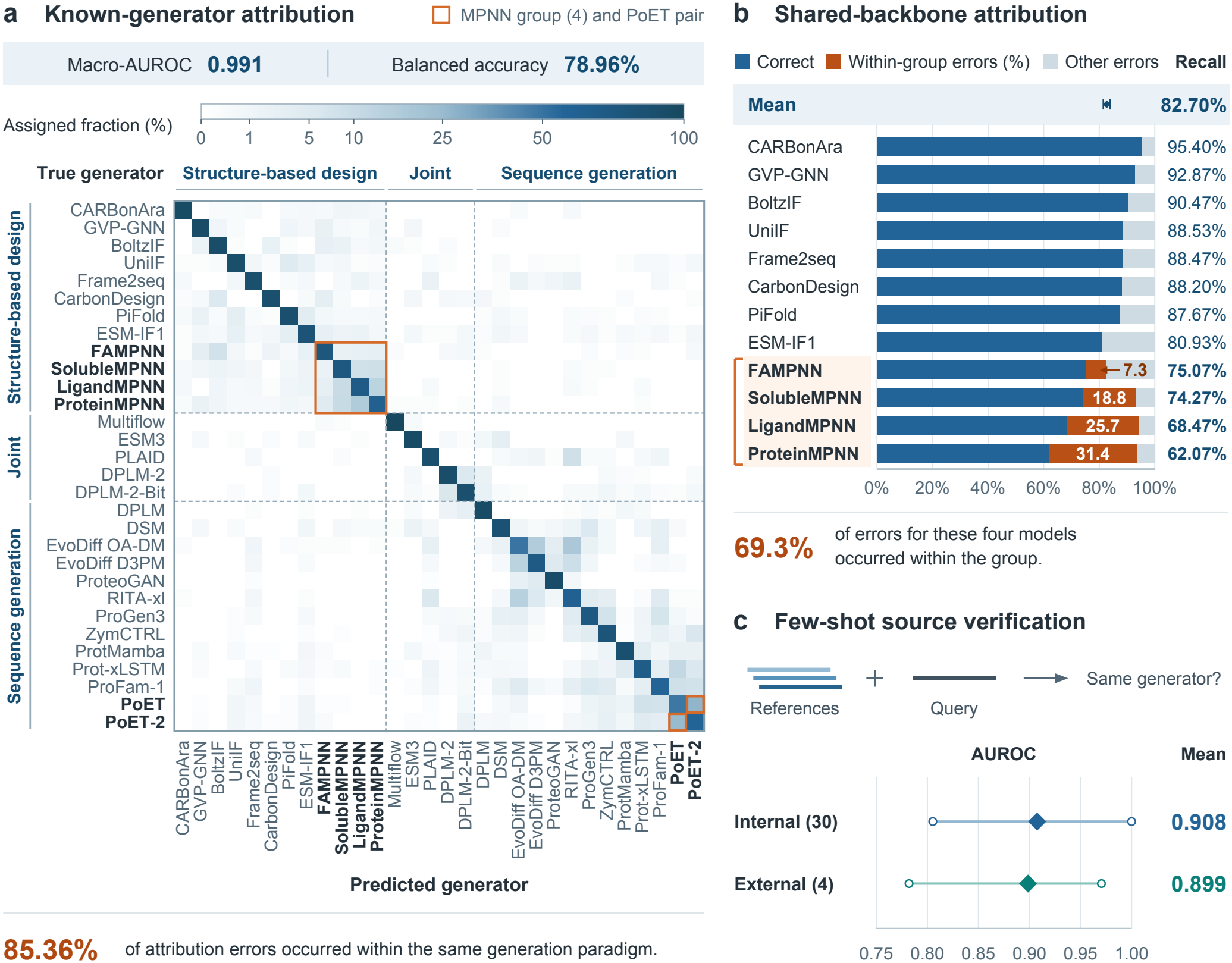
Attribution to known generators and few-shot verification of unseen generators. **a**, Attribution under the historical policy. Rows indicate true sources and columns predicted sources. Colours encode the square root of each within-row fraction. Tick labels show percentages. Dashed lines separate tasks. Joint denotes joint sequence–structure generation. Orange outlines mark four MPNN-related models and reciprocal errors between PoET and PoET-2. With sources weighted equally, 85.36% of all errors occurred within tasks. Balanced accuracy and macro-AUROC average recall and one-versus-rest AUROC, respectively, across the 30 sources. **b**, Twelve sources in **a** each produced one sequence per shared natural backbone (500 backbones, 6,000 sequences). The classifier retained all 30 labels. Blue denotes correct assignments, orange errors within the four bracketed models and grey other errors. Orange percentages use all outputs in each row. The 69.3% summary uses all errors from the four models. The diamond and whiskers show mean recall and its 95% confidence interval (Fig. S1). **c**, Verification under the revised policy. The schematic illustrates how reference sequences help test whether a query came from a candidate excluded from training the general scorer. Each enrollment allowed up to 100 requests. Internal confirmation comprised 7,127 queries from 30 generators and external testing 1,882 from four others. Diamonds show the equally weighted mean AUROC across candidates. Open circles mark the minimum and maximum.

What did these difficult-to-distinguish generators have in common? In 17 of the 18 pairs, both generators followed the same generative paradigm. Grouping all 30 generators into three paradigms—structure-conditioned sequence design, joint sequence and structure generation, and sequence generation—revealed that 85.36% of all attribution errors occurred within the same paradigm. This pattern suggests that different generative paradigms may leave distinct signatures in amino acid sequences. Reciprocal misclassification was particularly pronounced among certain models from the same family. The most striking example was PoET and PoET-2, with approximately one-quarter of each model’s outputs attributed to the other (Fig. 2a).

For structure-conditioned sequence design models, did source attribution depend on differences in the input backbones? We analysed sequences designed by 12 generators for the same set of 500 natural protein backbones. With all 30 candidate sources retained, the original classifier still achieved a mean attribution accuracy of 82.70% across the 12 generators. Notably, the four generators with the lowest attribution accuracy—ProteinMPNN, LigandMPNN, SolubleMPNN and FAMPNN—share related architectures. Of the misclassified sequences from these four models, 69.3% were attributed to another member of the group (Fig. 2b). These findings indicate that even when given identical structural inputs, different generators leave discernible signatures in the sequences they design.

The rapid emergence of new protein generators poses a practical challenge for source attribution, as incorporating each new model may require collecting large numbers of training examples and retraining the classifier. Could a small set of reference sequences from a new generator suffice to verify whether it also produced a given query sequence? We developed a few-shot source verification model that integrates protein language model representations, sequence similarity and physicochemical properties. Using sequences generated under the revised inference policy, we excluded a group of generators from training the general scoring model in each round and used valid outputs from up to 100 generation requests per candidate as reference sequences. The verifier distinguished outputs of the candidate generator from those of other generators with a mean AUROC of 0.908 across 30 generators in the internal confirmation set and 0.899 across four additional generators in the external test set (Fig. 2c). These results demonstrate that a small set of reference outputs enables source verification for generators unseen during training without requiring the general scoring model to be retrained. This provides a scalable approach to tracing the provenance of protein sequences as new generative models emerge.

### Source attribution errors point to shared sequence signatures across generators

A small subset of generator pairs accounted for a disproportionate share of source attribution errors (Fig. 2a). Could these errors reveal which generators share detectable sequence signatures? We trained 30 detectors, each to distinguish natural sequences from the outputs of a single generator under its original inference settings. Testing each detector on the other 29 generators yielded 870 directed comparisons. The classifier’s errors often pointed to the detectors that transferred best. For each test generator, we identified the source to which its sequences were most often misattributed and selected the detector trained on that source’s outputs. Across test generators, these detectors achieved a mean AUROC of 0.980, compared with 0.779 for the remaining detectors. Among the 29 candidates, the selected detector ranked first or second for 23 of the 30 test generators and in the top five for 27 (Fig. 3a).

**Figure 3.**
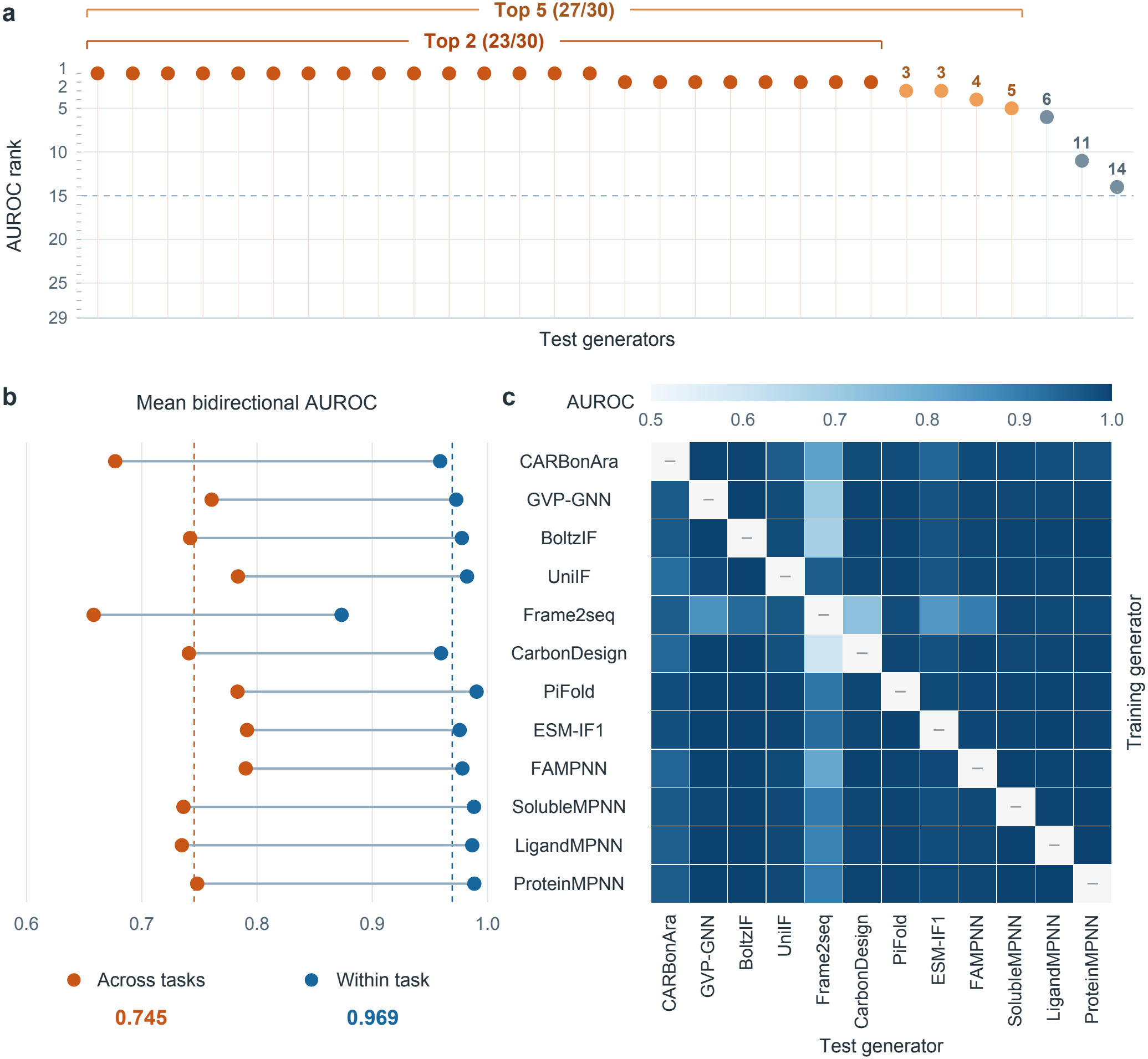
Source attribution errors and detection transfer across generators. **a**, For each test generator, the point shows the rank of the detector trained on its most frequent incorrect label. For example, UniIF outputs were most often misattributed to PiFold (Fig. 2a). The detector trained on PiFold outputs ranked first by AUROC among 29 detectors tested on UniIF. Dark orange, light orange and blue-grey indicate ranks 1–2, 3–5 and 6–29, respectively. The dashed line marks the median possible rank (15). **b**, Rows align with the backbone-conditioned design models in **c**. We averaged the two directions of transfer for each pair, then averaged over the other 11 design models (blue) or the 18 generators performing other tasks (orange). Vertical dashed lines mark means across the 12 rows. **c**, Rows indicate training sources and columns indicate test sources. Cells show mean ESM-C 6B detection AUROC across three training seeds under the historical policy. Excluding the diagonal leaves 132 directions. The 22 off-diagonal values in each model’s row and column average to its blue point in **b**.

This pattern extended beyond the most frequent attribution error. For each test generator, we compared two rankings of all 29 candidate sources, one by misattribution frequency and the other by the AUROC of the detector trained on each source’s outputs. The rankings were positively correlated for all 30 test generators (mean Spearman’s *ρ* = 0.607). We then restricted comparisons to models performing the same task, such as designing sequences for a given protein backbone. The correlation could be calculated for 29 test generators and remained positive for 28 of them (mean Spearman’s *ρ* = 0.706). These findings suggest that generators frequently confused by the classifier share sequence signatures that aid detection.

Of all source attribution errors, 85.36% involved generators performing the same task (Fig. 2a). Did detectors also transfer more readily within tasks than across them? We focused on the 12 backbone-conditioned sequence design models. For each model, we averaged AUROCs in both directions of transfer, separately for comparisons with the other 11 design models and with the 18 generators performing other tasks. Mean AUROC was higher within the design group than across tasks (0.969 versus 0.745), and all 12 models showed the same pattern (Fig. 3b,c). We observed similar but weaker trends for sequence generation and joint sequence–structure generation (Supplementary results). Together, these findings suggest that generators performing the same task tend to leave similar sequence signatures.

### Detectability of AI-generated proteins extends beyond conventional sequence statistics

The stronger transfer of detection performance between generative models that perform the same task suggests that their outputs share characteristic sequence features. Previous studies have reported differences in amino acid composition and residue repetition between natural proteins and the outputs of several generative models ^6;10;11^. To what extent can these common statistical biases explain the ability of detectors to generalize across generators?

If detection relies primarily on these statistical biases, we would expect its performance to decline as the biases diminish. The two inference policies described above provided an opportunity to test this hypothesis. We examined ten representative sequence properties spanning amino acid composition, compositional diversity, repetition and local residue arrangement. Switching from the historical to the revised inference policy brought the outputs of 27 of the 30 generators closer to natural sequences across these properties. Averaged across all generators and properties, the absolute standardized difference between generated sequences and natural sequences matched for length distribution decreased by 48.0% (Fig. 4a).

**Figure 4.**
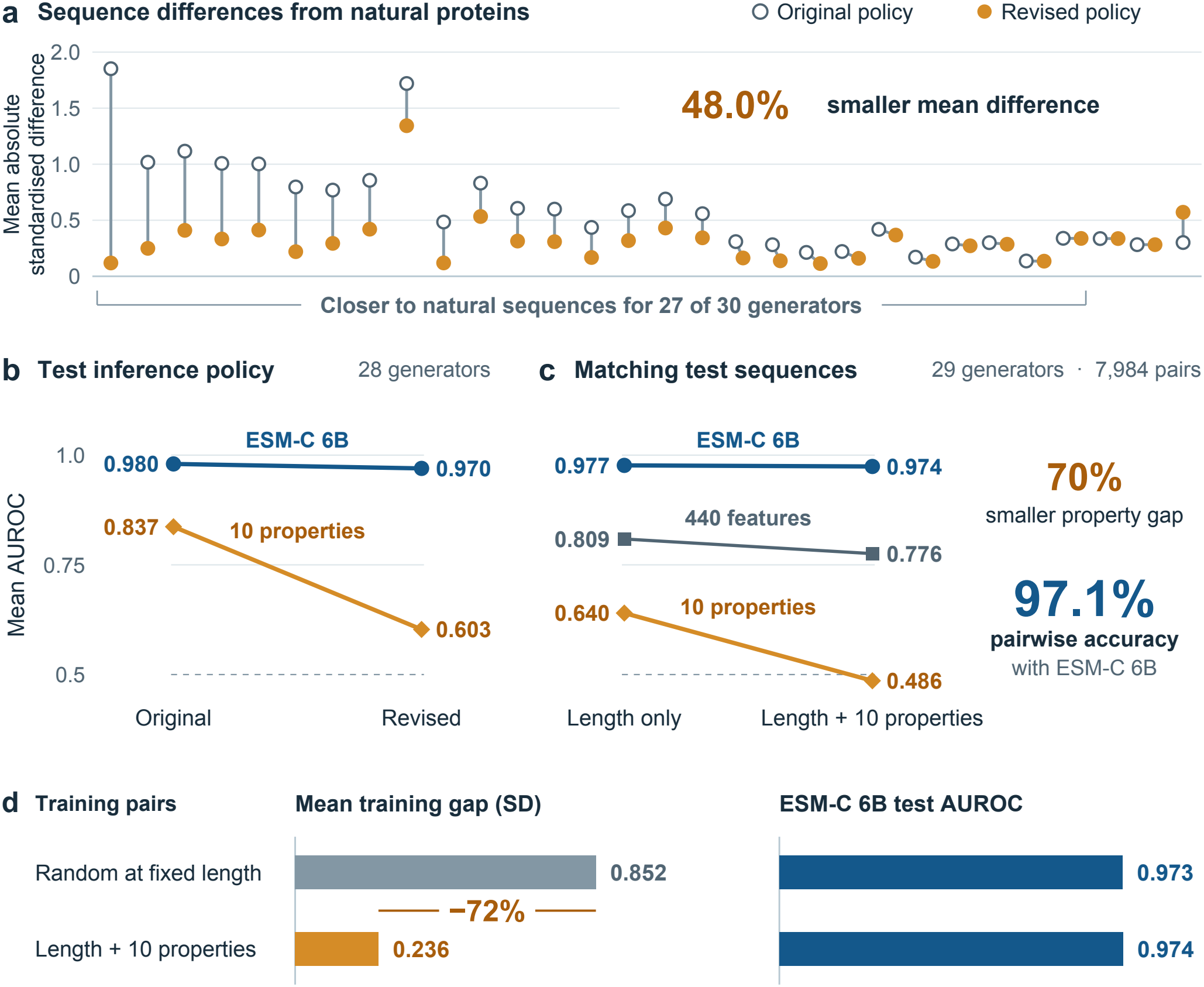
Sequence statistics and detection across generators. **a**, Each column shows one generator’s mean absolute standardized difference from natural references across ten properties. Open and orange points denote the original (historical in Fig. 1) and revised policies. The mean across 30 generators fell by 48.0% (Fig. S2a). **b**, Detectors trained under the original policy remained fixed. We compared outputs from the same 11,563 requests under both policies across 28 held-out generators. In **b** and **c**, blue circles denote ESM-C 6B, orange diamonds the ten-property classifier and dashed lines chance ranking. Mean AUROC weights generators equally. **c**, We held the revised-policy detectors and 7,984 generated sequences from 29 held-out generators fixed, matching natural references on length alone or on length and ten properties. Grey squares denote the 440-feature classifier (Fig. S3b). AUROC compares all generated–natural combinations within each generator. ESM-C 6B pairwise accuracy (97.1%) counts only designated pairs, awarding one point for a higher generated score and half for ties. **d**, With ESM-C 6B frozen, we refitted heads using natural training references permuted within lengths or jointly matched. The right column shows mean AUROC on the same 7,984 jointly matched test pairs. Mean absolute gaps across ten properties, measured in natural-reference standard deviations (SD), fell by 70% in test pairs (**c**) and 72% in training pairs (**d**).

Despite this substantial reduction in statistical biases, the detector based on representations from the protein language model ESM-C 6B retained strong discriminative power. We trained the detectors using natural sequences and outputs pooled from multiple generators under the historical inference policy. We then held the detectors fixed and evaluated them on previously unseen generators under both policies, using identical generation requests. Across the 28 generators whose outputs changed between policies, the mean AUROC of the ten-property classifier fell from 0.837 to 0.603, whereas that of the representation-based detector declined only from 0.980 to 0.970 (Fig. 4b). Retraining the latter directly on sequences generated under the revised policy yielded a nearly identical mean AUROC of 0.967 on the same test set (Fig. S3a).

Similar population means can conceal substantial differences between individual sequences. For each of 7,984 sequences produced by 29 held-out generators under the revised policy, we selected two natural counterparts, one matched for length alone and the other matched for both length and all ten sequence properties. We kept the detectors and generated sequences fixed, varying only the natural counterparts. Matching on the ten additional properties reduced the mean absolute within-pair difference across these properties by 70% relative to length matching alone. The mean AUROC of the ten-property classifier fell from 0.640 to near-chance performance (0.486), whereas that of the representation-based detector declined only from 0.977 to 0.974. Even within these closely matched pairs, the detector correctly identified the generated sequence in 97.1% of comparisons, on average across generators (Fig. 4c).

Because sequence properties were matched only at test time, the detectors could still have learned to exploit these statistical differences during training. We therefore extended matching to the training stage. We constructed two training sets using identical generated sequences while holding the lengths and reuse frequencies of their natural counterparts constant. Natural counterparts were selected at random in one set and additionally matched for the ten sequence properties in the other. Matching reduced the mean absolute within-pair difference across the ten properties by 72% relative to the randomized control. With the ESM-C 6B encoder frozen, we trained a separate classification head on each dataset. Evaluated on the same 7,984 matched test pairs, the detectors trained on the randomized and matched datasets achieved mean AUROCs of 0.973 and 0.974, respectively (Fig. 4d).

Together, these results demonstrate that the detectability of AI-generated proteins extends beyond conventional sequence statistics. Even when generated proteins closely resemble natural proteins across multiple statistical properties, the generation process leaves shared signatures in amino acid sequences that remain detectable across generative models.

### Signatures of AI generation persist in proteins that fold or function as designed

Can a protein’s amino acid sequence alone reveal its AI origin, even when the protein performs well in biochemical assays or folds as predicted? To address this question, we assembled 1,251 experimentally supported protein and domain designs from 13 studies, encompassing evidence of target binding, soluble expression, three-dimensional structure, cellular responses and catalytic activity. At its original threshold, calibrated to a target false-positive rate of 5% on natural proteins, the detector identified 1,078 of these designs as AI-generated, yielding an overall detection rate of 86.2% (Fig. 5).

**Figure 5.**
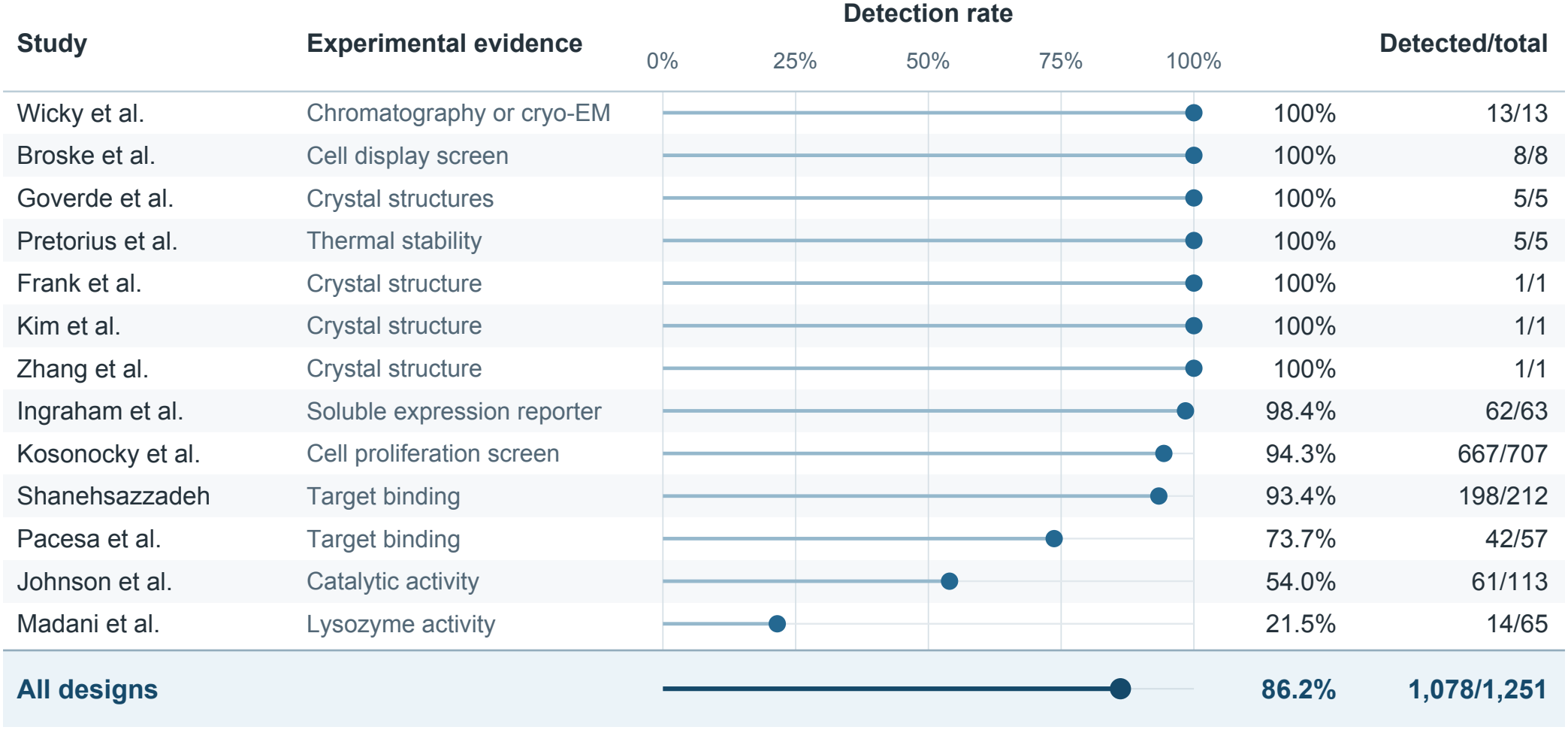
Signatures of AI generation in experimentally supported protein and domain designs. Points show detection rates by study in descending order. Lines extend from zero to each rate. Counts give designs detected over designs tested. We used the first ESM-C 6B detector trained on outputs from 30 generators and 24,000 natural sequences. Its threshold, calibrated for a 5% false-positive rate on natural sequences, remained fixed across studies. The final row counts each design once across 13 studies (1,078/1,251, 86.2%). The Shanehsazzadeh and Ingraham et al. cohorts include the 146 designs with binding confirmed by both laboratories and the nine with soluble expression confirmed by immunoblotting, respectively. The row for Johnson et al. combines rounds 2 and 3. Natural controls are reported separately in Supplementary results.

Signatures of AI generation were widespread across designs with diverse biochemical functions and biophysical properties. In a preprint by Shanehsazzadeh ^12^, two laboratories independently confirmed target binding for 146 designs, of which 134 (91.8%) were identified as AI-generated. The detector also identified all nine Chroma ^13^ designs with soluble expression confirmed by immunoblotting and all five highly thermostable *α*-solenoids reported by Pretorius et al. ^14^ The latter retained their secondary structure even at 90 °C.

These signatures persisted even when experimentally determined structures closely matched their computational design models. For a solubly expressed Chroma protein and a thermostable *α*-solenoid designed by Pretorius et al., the C*α* root-mean-square deviations between the crystal structures and their respective design models were just 1.0 Å and 0.89 Å. Even at the more stringent thresholds targeting a 1% false-positive rate on natural proteins, all three independently trained detectors identified both proteins as AI-generated.

Some AI-generated proteins, however, proved difficult to identify. In the second round of experiments by Johnson et al. ^15^, the detector identified only 32.3% (10/31) of the catalytically active designs. This low detection rate may reflect their close resemblance to natural proteins. Designs selected for this round shared 80–90% sequence identity with their nearest natural counterparts in the training set used by Johnson et al. The study by Madani et al. ^1^ offers a complementary clue at the protein family level. When we pooled five lysozyme families, the detection rate for active designs (21.5%, 14/65) was comparable to the false-positive rate for natural controls (23.1%, 12/52). Madani et al. fine-tuned ProGen on sequences from these five families and observed similar patterns of sequence conservation in generated and natural proteins within each family. We hypothesize that some signatures of AI generation arise from the overgeneralization of sequence patterns shared across protein families. These signatures may weaken as generated sequences more closely reflect family-specific evolutionary constraints.

## Discussion

As generative models learn the sequence patterns of natural proteins, they leave recognizable traces of their own in the sequences they generate. Across the 30 models we examined, errors in source attribution tracked how well detection transferred between models. The more often the classifier attributed sequences from one generator to another, the better a detector trained on the second generator generally performed at distinguishing the first generator’s outputs from natural proteins. Sequence features shared by generators may thus help detectors generalize across models while making it harder to identify the particular model that generated a sequence. The extent of this sharing was closely associated with the task the models performed and was especially pronounced among models that design sequences for a given protein backbone. Yet even when starting from identical backbones, different models left distinguishable signatures in their designs.

Previous work has identified generator-specific preferences in amino acid composition and other sequence properties ^6^. We found that changing sampling and filtering strategies alone, while keeping model weights and conditioning inputs fixed, brought several statistical properties of generated proteins substantially closer to those of natural proteins. Detectability declined only slightly as these statistical differences narrowed. Even when we reduced these differences during training, detectors still learned sequence features that generalized across generators. The commonly reported statistical biases therefore appear to capture only some of the differences that distinguish generated from natural proteins. Which other discriminative features generators share, and how these features arise, remain open questions.

Experimentally supported designs offer a clue to the origins of these signatures. Proteins that performed well in biochemical assays and folded almost exactly as designed could still carry clear signatures of AI generation. Success in designing a protein with a desired structure and function thus need not imply that a model has accurately reproduced the sequence distribution of natural proteins. Many amino acid sequences may satisfy a given structural or functional requirement, whereas individual protein families may have acquired distinct sequence preferences over their evolutionary histories. Despite differences in architecture and learning objectives, many generators learn general sequence patterns from data spanning a wide range of protein families. We hypothesize that these models may overgeneralize patterns shared across families in similar ways, capturing only part of the evolutionary constraints specific to each family. This common bias could contribute to the signatures we detect across generators. Notably, the model that Madani et al. ^1^ fine-tuned on lysozyme families reproduced the patterns of sequence conservation within those families, and we detected only a small fraction of its active designs. An open question is whether signatures of AI generation will become harder to detect as models capture family-specific evolutionary constraints more faithfully.

Inferring provenance from amino acid sequences complements generation records and active watermarking ^3^, particularly when records are incomplete or proteins were generated without a watermark. The ability to verify a previously unseen candidate generator using a small set of reference outputs also allows provenance checks to keep pace with the development of new models. In practice, the reliability of these inferences depends on which protein families are represented in the natural reference set, how similar the candidate generators are and how prevalent generated proteins are in the population being screened. Sequence-based inferences are therefore best used to guide further investigation alongside generation records and other independent evidence. Beyond tracing the origins of individual proteins, studying what makes generated proteins detectable offers a way to assess how faithfully generative models reproduce the sequence patterns of natural proteins.

## Methods

### Main benchmark and natural references

The main benchmark comprised 30 generators or model versions. Natural reference sequences were drawn from Swiss-Prot, UniRef50 and PISCES records whose origin and sequence eligibility had been checked ^16–18^. The two inference policies shared 13,240 natural sequences assigned to training (2,000), model selection (2,400), threshold calibration (2,000) and testing (6,840). Natural sequences contained 80–500 canonical amino-acid residues. Swiss-Prot and UniRef50 used release 2026_03; PISCES records were checked chain by chain against available structures and natural primary-sequence metadata. Fragments, documented engineered constructs and records with unresolved sequence-quality issues were not admitted directly. Registered relationships originated in a natural-only sequence graph and were updated as the natural pool expanded. Baseline edges in the original graph required at least 30% sequence identity and at least 80% coverage in both directions. Additional containment checks required at least 30% identity, at least 80% coverage of the shorter sequence, an alignment length of at least 50 and an E value no greater than 10^*−*5^; exact-substring relations were also checked. Their identities and roles were retained from the verified historical baseline; the natural test set was not treated as a newly collected blinded cohort. Neither identical natural sequences nor members of the same registered natural relationship group occurred across roles. The natural training and test sets contained 1,392 and 6,468 relationship groups, respectively; the validation and calibration sets contained 2,400 and 2,000 groups.

Generation inputs were assembled according to each model’s requirements, including natural backbones, natural parent sequences or homologous sequence contexts, functional labels, length and unconditional generation. Events with biological inputs inherited the role of their natural relationship group, and every actual input was checked for events involving multiple inputs. Generation without a natural parent was partitioned by independent generation event; common lengths or functional labels were not treated as homology groups. Input coverage was planned before generation using four length strata, 80–150, 151–250, 251–350 and 351–500 residues, covering distinct eligible relationship groups before adding further members within groups. All requests retained their assigned roles and generation records. Exact duplicates and sensitivity results excluding strings seen in training were recorded separately. Of 15,000 test requests per policy, 14,921 yielded scorable sequences under the historical policy and 14,773 under the revised policy. Under the revised policy, one ZymCTRL test event yielded the same sequence as two auxiliary validation events, neither used for model selection. We excluded that test event from detection and few-shot verification and matched the remaining 14,772 test records by source, generation event and full sequence. For detection we retained the fitted models and natural calibration thresholds and recomputed source-specific metrics and intervals on the common test set.

### Paired inference policies and scorable outputs

Each generator received 2,000 training, 500 validation and 500 test requests under each policy, giving 180,000 requests overall. Policies used matched model weights, actual conditioning inputs, roles and base random seeds, although different algorithms can consume random numbers differently. The historical policy restored the recorded model-specific inference settings. The revised policy used an effective temperature of 1 for applicable categorical sampling steps and reduced or disabled additional probability truncation, repetition penalties, annealing or candidate selection as appropriate for each implementation. Models whose native mechanisms were unchanged served as unchanged controls. Additional changes in selected implementations replaced maximum-probability or candidate-search readouts with categorical sampling, or confidence-ranked position selection with uniform selection. CarbonDesign used a fixed five-cycle conditional sampling chain. The revised policy therefore retained model-specific generation mechanisms, and finite iterative procedures were not interpreted as exact or equilibrium samples from a model joint distribution. This comparison therefore concerns multiple inference-policy changes and is not a uniform, single-parameter temperature experiment.

A request was a prespecified combination of inputs and random seed. Multiple attempts or candidate selection within a model’s historical native workflow were retained as part of that policy. Neither policy used dataset-level quality-based top-ups or a quota of unique outputs, and historical output inventories did not substitute for fresh requests. Native spacing, boundary markers and infilling formats were reconstructed only using verified decoding rules, without deleting or replacing residue symbols. Scorable outputs were non-empty sequences supported by the encoder, including the 20 canonical amino-acid symbols and B, X, Z, O and U; sequences were encoded without truncation. Empty outputs or unresolved unsupported symbols were classified as unscorable, with the original request denominator retained. The canonical 80–500-residue subset was analysed as a separately labelled sensitivity view rather than substituted for the primary population. Of the 500 validation requests per generator, 200 were designated for primary model selection using only input metadata before generation. The remaining 300 were not used for model selection or as replacements for unscorable primary-validation events.

Generator versions and settings for both policies are detailed in Supplementary methods.

### Sequence representations, detector training and the statistical baseline

The primary detector used a frozen ESM-C 6B encoder ^8;9^, averaging final-layer residue embeddings while excluding padding and special tokens to obtain a 2,560-dimensional sequence vector. For the dedicated representation-scale comparison, ESM-C 600M supplied 1,152-dimensional vectors using the same pooling procedure. For binary classification, each input dimension was standardized using the mean and standard deviation of the natural training set, with a standard-deviation floor of 10^*−*6^. Test, calibration and generated data did not enter estimation of these preprocessing parameters. The sequence-statistic baseline used log sequence length, 13 predefined properties and a missingness indicator for each variable; property definitions are given below. Missing values were imputed with the natural-training median, or zero if the entire reference column was missing, before standardization against the same training reference. For encoder-supported noncanonical residues, length was retained and properties undefined under the canonical alphabet were marked missing.

The detection head contained two fully connected hidden layers of widths 512 and 128, each followed by layer normalization, GELU activation and dropout with probability 0.2, and a final scalar output. Heads were trained with binary cross-entropy and AdamW ^19^ at a learning rate of 3 *×* 10^*−*4^ and weight decay of 10^*−*3^. Each batch comprised 256 natural and 256 generated sequences sampled with replacement. Generated training sources received equal total sampling weights. Within each source and the natural class, sequences were stratified by actual output length into *≤*150, 151–250, 251–350 and >350 residues; occupied strata were equally weighted, relationship groups were equally weighted within strata, and events were equally weighted within groups. Main detection heads were fitted in CPU single precision with frozen representations; representation-based and sequence-statistic classifiers used the same head architecture and training rules.

Training ran for at most 2,400 steps, with validation every 200 steps and early stopping after four consecutive validation checks without improvement once 600 steps had been completed. The selection objective was 0.8 TPR + 0.2 AUROC, where TPR was calculated at the weighted 95th percentile of natural validation scores and AUROC was the area under the receiver operating characteristic curve. Ties were resolved by lower class-balanced cross-entropy and then by the earlier step. The natural validation set used for this objective was distinct from the final threshold-calibration set. Each configuration used training seeds 2026110501, 2026110502 and 2026110503, retaining the model at its selected validation step.

### Seen-source and generator-held-out evaluation

Seen-source detectors were trained on all 30 generators and evaluated on new test outputs from those sources. Generator-held-out evaluation excluded one predefined group at a time from detector fitting, preprocessing estimation and model selection, using the remaining sources for fitting. The groups were inherited from a historical partition based on model metadata and conditioning type; they were not revised using detection scores or representation distances and did not enforce complete separation of model families. The groups were G1: ProGen3-1B, DPLM-650M, Multiflow, ProteinMPNN (v48_020), ESM-IF1, GVP-GNN and Frame2seq; G2: ZymCTRL, PoET-2, EvoDiff-OA-DM-38M, SolubleMPNN (v48_020), PiFold and ProteoGAN; G3: RITA-xl, ProtMamba-107M, PoET, EvoDiff-D3PM-BLOSUM-38M, ESM3-open-small, LigandMPNN (v32_010_25) and CARBonAra; G4: DSM-650, PLAID-100M, FAMPNN-0.3Å, BoltzIF, Prot-xLSTM-102M and ProFam-1; and G5: DPLM-2-650M, DPLM-2-Bit-650M, UniIF and CarbonDesign. Detectors were trained, selected and tested separately for each inference policy; the main policy comparison did not test direct transfer of the same detector to the other policy’s outputs.

### Thresholds, weighted metrics and uncertainty in the main benchmark

After model selection, the independent set of 2,000 natural calibration sequences determined a weighted 95th-percentile threshold for each model, training seed and policy. A sequence was classified as AI-generated only when its score strictly exceeded the threshold. Calibration and test naturals, and test events within each generated source, received equal sampling-group weights with equal weights among records within a group. TPR was the weighted fraction of the evaluated generated outputs classified as positive; the observed false-positive rate was calculated on the 6,840 natural test sequences using the same weighting rule. Weighted AUROC estimated the ordering probability of a generated–natural sequence pair, assigning half credit to tied scores. Metrics were averaged across the three training seeds and then equally across generators. Held-out summaries used each source’s results from the corresponding source-excluded model.

Ninety-five per cent intervals for main-benchmark detection rates were obtained from 2,000 shared group-level Poisson bootstrap replicates. Evaluation records connected by known natural-input relationships, a common original generation event or an identical output string formed uncertainty groups. These groups affected resampling only, without changing roles, inclusion or point-estimate weights. Each group received a Poisson weight with mean 1 in each replicate; the same weight was shared across all relevant sources, models and policies to retain dependence in comparisons. Within-source weighted detection rates were recomputed and aggregated across seeds and sources, and intervals were the 2.5th and 97.5th percentiles of the replicate distribution. Intervals were conditional on the fitted detectors, fixed calibration thresholds and evaluated source set, and did not include retraining, recalibration or sampling of future generators. AUROCs in Fig. 1 were reported as point estimates. Unscorable counts, scoring coverage, source-specific results and prespecified sensitivity views were retained separately; unscorable outputs were not assigned positive or negative predictions in the detection-rate denominator.

### Source attribution and evaluation with shared backbones

Source attribution used the 30-source dataset generated under the historical inference policy, retaining its original training, model-selection and test roles. Frozen ESM-C 6B representations were supplied to the feed-forward classifier described above, with a 30-class output layer trained on generated sequences using multiclass cross-entropy. Input standardization was estimated from the pooled generated training sequences. Natural sequences were neither a thirty-first class nor part of this standardization population. Training sampling weighted sources equally and, within each source, weighted occupied length strata, relationship groups within strata and events within groups equally. The architecture, optimizer, update limit and three random seeds matched the main detection experiment. Checkpoints were selected every 200 updates by validation macro-F1, breaking ties by lower cross-entropy. The highest-scoring of all 30 outputs defined the predicted source. Source-balanced accuracy was the equally weighted mean of source recalls. Confusion-matrix rows were normalized within true source using relationship-group weights and then averaged over seeds.

For each candidate generator, we used its softmax score to compute a one-versus-rest AUROC, weighting the 29 competing sources equally. We averaged AUROCs equally across candidates and training seeds. For each generator pair, we calculated AUROC in each direction using the respective candidate’s score and averaged the two values. We used 0.95 as a post hoc descriptive cut-off. The share of errors attributable to a set of pairs was the sum of their misattribution probabilities in both directions divided by the sum of all off-diagonal entries in the confusion matrix.

The shared-backbone evaluation prespecified 12 backbone-conditioned generators: ProteinMPNN, SolubleMPNN, LigandMPNN, ESM-IF1, PiFold, CARBonAra, GVP-GNN, Frame2seq, FAMPNN, BoltzIF, UniIF and CarbonDesign. Generation requests and output records were joined to identify test inputs with exactly matching natural parent sequences and backbone files. We verified relationship groups and data roles, absence of side chains and freedom to redesign every target position. This metadata-only intersection, selected without attribution scores, comprised 500 common backbones and 6,000 generated sequences (Fig. S1). The original 30-class classifiers were applied without retraining or restricting candidate labels, with equal weight assigned to the 12 evaluated sources. For both attribution evaluations, 95% intervals were the 2.5th and 97.5th percentiles of 2,000 Poisson bootstrap replicates of relationship components. Shared components received the same resampling multipliers across sources and classifiers, followed by within-source renormalization. Intervals were conditional on fitted classifiers and the specified sources and excluded retraining uncertainty.

### Few-shot source verification for an unseen candidate generator

We evaluated candidate-source verification on 14,772 generated test sequences under the revised generation settings. Each panel included 18 generators for learning source features, six development generators for score combination and threshold calibration, and six held-out generators eligible as targets or competitors. Across 31 panels, each ordered pair among the 30 generators was assigned once. For example, with PoET as target and PoET-2 as competitor, only PoET was enrolled. Accepting a PoET query counted as a detection and accepting a PoET-2 query counted as a misattribution. Exchanging their roles defined a second direction. Both generators were held out of feature learning and development calibration in their assigned panel. All positive and negative queries in this evaluation were generated sequences.

For each target, we sampled up to 100 archived generation requests from its input distribution before inspecting their outputs. Failed, duplicate and unusable outputs consumed the budget without replacement requests. For each target in each panel, four independent enrollments were scored separately. Known input parents or relationship groups separated references from queries. The baseline averaged a general source score and a small target-specific classifier score. The general score combined frozen ESM-C 6B and 600M whole-chain representations with sequence and local residue features. The target-specific classifier used the usable enrollment references and negatives from historical sources, with parent-grouped cross-validation followed by fitting on all usable references. The joint method added two corrections to the baseline score. The first measured query typicality from nearest-neighbour distances in representation and physicochemical feature spaces after adding the query to the enrollment set. The second adjusted the relative weights of existing scorers using chain length, amino-acid composition, hydrophobicity, charge and predicted secondary structure, among other features. Protein encoders and weights learned across historical sources stayed fixed during enrollment. Each prediction used only the current query and its enrollment.

For each method and panel, thresholds targeted a 3% competitor false-positive rate on an independent development partition. Only scores strictly above threshold counted as positive. Keeping all queries with a shared parent on the same side yielded 7,645 discovery and 7,127 confirmation queries from the same generators. After screening on discovery queries against prespecified criteria, we locked a single candidate for confirmation. We weighted parent groups equally within each source and averaged detection and misattribution rates equally over enrollments and the 870 directions. AUROC and equal error rate were computed separately for each direction and enrollment before averaging. AUROC estimated the probability that a target query outranked a competing query, assigning half credit for ties. Equal error rate was interpolated where false-positive and false-negative rates coincided. The 95% interval for the confirmation detection-rate difference used 5,000 paired target-generator bootstrap resamples. For four additional generators, each enrolled once, we applied the first internal panel’s scoring rules and thresholds across 12 directions. Paired external intervals used 2,000 bootstrap resamples of 1,088 shared query-parent groups. These external sequences had previously been used to assess other methods. Separate analyses matching observed false-positive rates used test competitors and describe performance at a common error rate.

### Detection transfer across generators

After the main benchmark, we expanded the natural training set from 2,000 to 24,000 sequences for the analyses of detection transfer, sequence statistics and external designs. We extended the original candidate list in order, excluding candidates that shared known relationship groups with any other data split. We retained the original natural validation, calibration and test sets and re-estimated input standardization parameters from the respective training data. These analyses were retrospective.

Under the historical policy, we trained a separate ESM-C 6B detector on the outputs of each generator and the common natural training set. For each test generator, we ranked the detectors trained on the other 29 generators by their AUROC on that test generator, averaging each directed AUROC across three training seeds. We excluded the true source from the corresponding row of the attribution matrix and paired each candidate’s misattribution frequency with the AUROC of the detector trained on that candidate. We compared the detector selected by the highest misattribution frequency with the remaining detectors. We calculated Spearman’s rank correlation across all candidates and separately within the same generation task, giving each evaluable test generator equal weight. For comparisons between tasks, we first averaged the two directions of transfer for each generator pair. We then calculated separate means for each generator over partners performing the same task and partners performing other tasks.

### Sequence statistics and natural references

We selected ten properties for comparing inference policies and matching sequences. Four described composition, comprising the combined fraction of lysine and glutamate, the fraction of charged residues (D, E, K and R), charge balance (the fraction of K and R minus the fraction of D and E) and the fraction of hydrophobic residues (A, V, I, L, M, F, W and Y). With *p*_*a*_ denoting the frequency of amino acid *a*, we calculated compositional entropy *H* = *−* ∑_*a*_ *p*_*a*_ log_2_ *p*_*a*_ for the full sequence and averaged local entropy over all overlapping 12-residue windows. Repetition measures were the fraction of adjacent residues that were identical and dipeptide repetition, 1 *− U*_2_/(*L −* 1), where *U*_2_ is the number of distinct dipeptides in a sequence of length *L*.

Two further measures quantified local clustering of hydrophobicity and charge. Let *z*_*i*_ denote hydrophobic membership or residue charge (1 for K or R, *−*1 for D or E and 0 otherwise), with sequence mean *µ* and population variance *v*. We averaged the squared deviations of all overlapping nine-residue window means from *µ*, divided by *v* and subtracted the expectation under random ordering at fixed composition, (*L −* 9)/[9(*L −* 1)]. The 13-property baseline in the main benchmark omitted the combined lysine and glutamate fraction and added the combined fraction of glycine and proline, the aromatic fraction (F, Y and W) and two adjacency measures for hydrophobicity and charge. For each adjacency measure, we averaged (*z*_*i*_ *− µ*)(*z*_*i*+1_ *− µ*) over adjacent positions, divided by *v* and added 1/(*L −* 1). Clustering measures were undefined when *v* = 0.

For each generator, policy and property, we included test sequences of 80–500 canonical residues with a measurable value. Generated sequences shared equal weight within equally weighted sampling groups. For natural references, we weighted relationship groups equally within each of the four length strata and matched the total weight of each stratum to that of the generated sequences. We divided the absolute difference in weighted means by the square root of the mean of the two weighted population variances. We averaged these differences equally across the ten properties and 30 generators. The relative reduction was one minus the ratio of the revised to the historical mean.

### Cross-policy detection and statistical classifiers

Using the same five generator folds, we trained detectors under one policy, fixed each detector and its preprocessing, and tested outputs from the same requests under both policies. We also trained detectors under the target policy and evaluated them on the same test set. Of 14,695 requests with scorable outputs under both policies, we excluded one for which an output exactly matched a training sequence. We assessed Frame2seq and ProteoGAN separately as their outputs were unchanged. For the other 28 generators, we compared all three detectors on the 11,563 requests for which all 440 features were measurable under both policies. We used the same 6,840 natural test sequences and the weighting scheme of the main benchmark.

The ten-property classifier used additive logistic regression with missing values imputed by the corresponding training medians. We used the main validation criterion to select linear or piecewise linear functions and the strength of the quadratic penalty (0.1, 0.01 or 0.001). Knots were placed at the weighted 10th, 30th, 50th, 70th and 90th training percentiles of each property. The extended classifier used 20 scalar properties, 20 amino acid frequencies and 400 ordered dipeptide frequencies. The 20 properties comprised the original 13 plus the combined lysine and glutamate fraction, the fraction of tripeptide positions represented by distinct tripeptide types, the absolute and fractional length of the longest run of identical residues, the fraction of residues in runs of at least four identical residues, mean Kyte–Doolittle hydropathy and theoretical isoelectric point. We retained training sequences with complete features, restored the total weights of each class and source and fitted logistic regression with a quadratic penalty to the 440 standardized features (inverse regularization strength *C* = 0.01).

### Matching test and training sequences

Under the revised policy, we matched generated and natural sequences separately for each generator. The ratio of the longer to the shorter sequence length could not exceed 1.10. Joint matching additionally required each of the ten absolute property differences to be at most 0.75 sample standard deviations of the natural reference in that split. We used only length and those ten properties for matching. For the same 7,984 generated sequences from 29 held-out generators, we kept the detectors fixed and used either length-matched or jointly matched natural references. We expressed absolute differences within pairs in natural standard deviations, averaged across properties and pairs within each generator, and gave generators equal weight. AUROC compared all generated and natural scores within each generator. Paired ranking accuracy compared only designated pairs, assigning half credit to ties.

To assess matching during training, we matched sequences jointly within the training and validation splits separately. For the randomized control, we permuted the identities of eligible natural training sequences within exact lengths. A common permutation across generators preserved the lengths in each pair and the multiplicities of natural sequences. Both groups used the same generated training sequences, jointly matched validation set and matched test set. We froze the ESM-C 6B encoder and refitted classification heads in each fold with the same three seeds, sampling generators equally and pairs equally within each generator.

### External designs with experimental support

We assembled protein and domain designs of 80–500 canonical residues that could be linked to individual experimental records in 13 studies ^1;2;12–15;20–26^. We used the experimental criteria reported in each study and checked for duplicates by design identifier and full sequence. Designs with multiple endpoints or structural records contributed once to the overall count. We checked for exact sequence matches to the historical benchmark and expanded natural training set and retained similar sequences. We counted natural controls and assay references separately.

We used the ESM-C 6B binary detector trained on historical outputs from all 30 generators and 24,000 natural sequences. The first training seed (2026110501) provided the primary per-design calls. We assessed the other two runs separately for consistency. Each detector retained its own thresholds calibrated to target false-positive rates of 5% and 1% on natural sequences. Only scores strictly above the corresponding threshold counted as positive. We used no external data for refitting or recalibration. The overall detection rate was the fraction of distinct designs classified as AI-generated, with each design weighted equally.

## Supplementary results

### Detection and misattribution in few-shot source verification

Fig. 2c measures how well the verifier ranks a candidate’s outputs above those of other generators. Acceptance also depends on the threshold. For each method and panel, we fixed the threshold on development data at a target misattribution rate of 3% (Supplementary Table S1). Detection and misattribution denote the fractions of queries accepted from the candidate and from competing generators, respectively.

**Supplementary Table S1.**
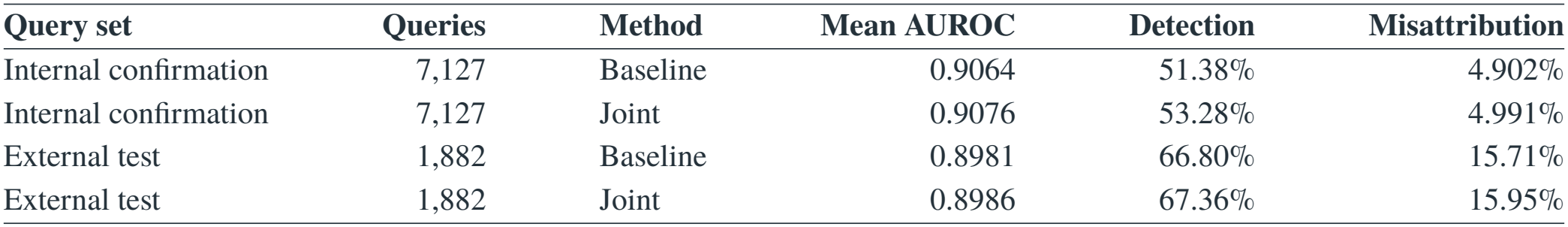
Few-shot verification at thresholds fixed on development data.

| **Query set** | **Queries** | **Method** | **Mean AUROC** | **Detection** | **Misattribution** |
|---|---|---|---|---|---|
| Internal confirmation | 7,127 | Baseline | 0.9064 | 51.38% | 4.902% |
| Internal confirmation | 7,127 | Joint | 0.9076 | 53.28% | 4.991% |
| External test | 1,882 | Baseline | 0.8981 | 66.80% | 15.71% |
| External test | 1,882 | Joint | 0.8986 | 67.36% | 15.95% |

#### Internal confirmation

We weighted the 870 directions among 30 generators equally, averaging over four enrollments per candidate in each panel. Each 100 requests yielded a mean of 98.49 usable references and a minimum of 48. The joint verifier increased detection by 1.90 percentage points over baseline (95% paired bootstrap interval across target generators, 1.19 to 2.59).

#### External testing

We kept the scoring rules and thresholds from the first internal panel. We enrolled Dayhoff ^27^, GCA ^28^, GraDe ^29^ and MapDiff ^30^ once each. The 100 requests per generator yielded 34, 4, 8 and 8 usable references, respectively. Averaging equally over 12 directions gave a detection difference of 0.56 percentage points (95% paired bootstrap interval across parent groups, *−*0.12 to 1.24). The joint verifier attributed 74.05% of GCA queries to MapDiff and 34.30% of MapDiff queries to GCA.

#### Retrospective comparisons at equal misattribution rates

At the baseline rate of 4.902% on internal confirmation queries, the joint verifier detected 52.88% of target outputs, a gain of 1.50 percentage points. At 5% misattribution on external queries, baseline and joint detection rates were 45.55% and 45.64%. The difference calculated before rounding was 0.10 percentage points (95% interval, *−*1.12 to 1.72). These comparisons used test competitors and cannot establish thresholds in advance.

#### Component comparisons on all internal queries

The 14,772 queries included 7,645 discovery queries used for method selection and 7,127 confirmation queries. The joint verifier achieved a mean AUROC of 0.9079 and a mean equal error rate of 14.93%, the latter measured where misattribution and miss rates coincided. At fixed thresholds, baseline and joint detection rates were 51.22% and 53.10%, with misattribution rates of 4.882% and 4.970%. Adjusting scorer weights by sequence properties alone gave 52.62% detection and 5.076% misattribution. Adding only a measure of how typical a query was of the reference set gave 51.82% and 4.768%, respectively.

At a common misattribution rate of 4.882% across all internal queries, the joint verifier detected 52.70% of target outputs. Substituting global weights or removing chemical features from the typicality score gave 52.76% and 52.70%, respectively. These comparisons do not isolate an independent gain from explicit physicochemical features.

### Misattribution and detection transfer across three generation tasks

#### From misattribution to transfer

The 30 detectors trained on individual generators achieved a mean AUROC of 0.786 across 870 directed comparisons. For each test generator, we selected the detector trained on the most frequent incorrect source (Fig. 3a). Of the 30 selections, 15 ranked first, eight second and four third to fifth.

**Supplementary Table S2.**
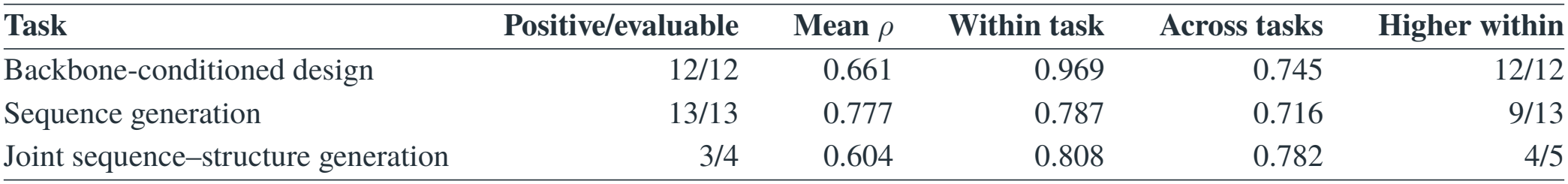
Within-task rank correlations and mean bidirectional AUROC.

| **Task** | **Positive/evaluable** | **Mean** *ρ* | **Within task** | **Across tasks** | **Higher within** |
|---|---|---|---|---|---|
| Backbone-conditioned design | 12/12 | 0.661 | 0.969 | 0.745 | 12/12 |
| Sequence generation | 13/13 | 0.777 | 0.787 | 0.716 | 9/13 |
| Joint sequence–structure generation | 3/4 | 0.604 | 0.808 | 0.782 | 4/5 |

In Supplementary Table S2, Spearman’s *ρ* compares two rankings of candidates performing the same task, one by misattribution frequency and the other by detection AUROC. Each joint generator had only four such candidates. PLAID had no misattributions to any of them, precluding a correlation estimate but allowing bidirectional AUROC comparisons. Of 29 estimable correlations, 28 were positive. The exception was ESM3 (*ρ* = *−*0.105). The within-task mean of 0.706 and the all-candidate mean of 0.607 cover different candidate sets and different numbers of evaluable generators.

#### Direction and exceptions

All 12 backbone-conditioned design models showed higher mean AUROC within their task than across tasks (Fig. 3b). This held for each training seed and after length balancing. Bidirectional means can conceal asymmetry. Training on Frame2seq and testing on BoltzIF gave an AUROC of 0.933, compared with 0.682 in reverse (Fig. 3c).

Of 435 generator pairs, 159 showed no misattributions in either direction on the test set. Five of these pairs had detection AUROCs above 0.95 in both directions. Training on CARBonAra and testing on GVP-GNN gave an AUROC of 0.997, compared with 0.958 in reverse. Sources the classifier distinguished could therefore share signatures useful for detection.

#### Cluster stability

In 99.7% of 2,000 bootstrap samples, the 11 backbone-conditioned design models other than Frame2seq formed a single branch. The ProteinMPNN, SolubleMPNN and LigandMPNN subbranch recurred in 99.9% of samples, the DPLM, DPLM-2 and DPLM-2-Bit branch in 100% and the two EvoDiff models together in 99.9%. These frequencies describe selected branches. Cutting the full tree into two groups before and after length balancing gave an adjusted Rand index of 0.709, indicating that length weighting affected the overall partition.

### Direction of transfer and residual statistical information after matching

#### Property coverage

Mean deviation from natural sequences decreased for 27 of 30 generators. Frame2seq and ProteoGAN produced unchanged outputs, and only DPLM-2 showed an increase (Fig. S2a). Using all measurable values under each policy, the mean absolute standardized difference across ten properties fell from 0.6175 to 0.3210 (48.0%). Restricting each property to requests with measurable values under both policies gave a decrease from 0.6096 to 0.3223 (47.1%).

#### Cross-policy detection

Across the 28 generators with changed outputs, 11,563 requests yielded all 440 features under both policies. With training fixed to the original policy, switching to revised-policy test outputs reduced mean AUROC for the 440-feature classifier from 0.887 to 0.761. In the reverse direction, mean AUROC rose from 0.628 to 0.671 for the ten-property classifier but fell from 0.807 to 0.724 for the 440-feature classifier and from 0.967 to 0.917 for ESM-C 6B (Fig. S3a). The ten-property classifier thus declined in only one direction.

#### Test pairs

Under the revised policy, 7,984 of 11,204 eligible generated representatives entered the analysis. Multiflow yielded seven pairs, below the minimum of 50 per generator. Joint matching reduced the mean absolute gap for every property (Fig. S2b). Mean AUROC for the 440-feature classifier fell from 0.809 to 0.776. After matching, its AUROC was lower than that of ESM-C 6B for all 29 generators (Fig. S3b).

Tightening each property tolerance from 0.75 to 0.50 natural-reference standard deviations left one pair for Multiflow and 47 for LigandMPNN. The remaining 28 generators contributed 3,621 pairs. Mean AUROC was 0.491 for the ten-property additive classifier and 0.979 for ESM-C 6B. The tighter tolerance also changed which generators and sequences qualified, limiting direct comparisons.

**Supplementary Table S3.** Mean AUROC on the same 7,984 jointly matched test pairs after refitting.

| **Natural training references** | **Ten-property boosted trees** | **440-feature logistic regression** | **ESM-C 6B** |
|---|---|---|---|
| Permuted within lengths | 0.494 | 0.770 | 0.973 |
| Matched on length and ten properties | 0.576 | 0.784 | 0.974 |

#### Training pairs

Under joint matching, mean ESM-C 6B AUROC rounds to 0.974 in both Fig. 4c and Fig. 4d. The former varies natural test references with the detector fixed. The latter refits the head with joint matching in training and testing. Boosted trees retained some discrimination using only the ten properties (Supplementary Table S3). The detector could therefore still exploit these properties or their combinations.

### Study composition, detection thresholds and natural controls

#### Study composition

Fig. 5 pools individual designs. The cell proliferation screen of Kosonocky et al. contributed 707 of the 1,251 designs, all receptor domains, of which 667 were detected (94.3%). The remaining 12 studies contributed 544 designs, of which 411 were detected (75.6%). The pooled rate reflects the mix of studies, which differed in size and experimental criteria.

#### Thresholds and natural controls

At thresholds targeting a 5% false-positive rate on natural sequences, three independently trained detectors identified 1,078, 1,086 and 1,096 designs. At the 1% target, the corresponding counts were 950, 986 and 963. Of 81 natural controls, the first detector misclassified 13 (16.0%) at the 5% target and eight (9.9%) at the 1% target. The controls covered only some studies and cannot provide a false-positive rate for all external cohorts.

The following comparisons use the first detector at the 5% target, as in Fig. 5. False positives comprised one of 20 natural enzymes from round 2 of Johnson et al. and 12 of 52 from Madani et al. None of the nine separately matched natural structural controls tested positive.

#### Experimental criteria

The detector identified 198 of 212 binding-positive designs in the preprint by Shanehsazzadeh, including 134 of 146 confirmed by both laboratories. It identified 62 of 63 reporter-positive designs from Ingraham et al., including all nine with soluble expression confirmed by immunoblotting. All 13 designs from Wicky et al. were detected, comprising 11 with the expected chromatographic profiles and two subunits of assemblies resolved by cryo-electron microscopy.

#### Enzyme designs and family composition

The detector identified 61 of 113 active enzyme designs from Johnson et al., including 10 of 31 in round 2 and 51 of 82 in round 3. Selection criteria differed, and only round 2 had natural controls from the same round. In each of the five lysozyme families studied by Madani et al., the detection rate for designs exceeded the false-positive rate for natural controls. Pooling families reversed this relationship (Supplementary Table S4).

**Supplementary Table S4.** Sequences classified as AI-generated by lysozyme family in Madani et al.

| **Family** | **Designs detected/total** | **Detection rate** | **Natural false positives/total** | **False-positive rate** |
|---|---|---|---|---|
| PF00959 | 2/15 | 13.33% | 0/12 | 0.00% |
| PF01832 | 4/5 | 80.00% | 5/14 | 35.71% |
| PF05838 | 5/34 | 14.71% | 1/16 | 6.25% |
| PF06737 | 2/2 | 100.00% | 6/7 | 85.71% |
| PF16754 | 1/9 | 11.11% | 0/3 | 0.00% |
| Pooled | 14/65 | 21.54% | 12/52 | 23.08% |

Family composition helps explain this reversal. PF01832 and PF06737 accounted for 11 of 12 false positives. Together they contributed 21 of 52 natural controls but only seven of 65 designs. PF06737 had just two designs, illustrating the uncertainty of individual family estimates.

### Scope of inference

#### Generator coverage

Held-out evaluation assessed transfer to the generators studied here. The shared-backbone analysis included only 12 of these generators but retained all 30 candidate labels (Fig. S1). The difference in accuracy between the 12-source subset and the full set cannot be attributed to backbone sharing alone.

#### Query composition

Few-shot verification requires a named candidate and reference outputs. Discovery and confirmation used distinct parents from the same generators. A single enrollment for each of the four additional generators leaves variation across reference sets unmeasured. All queries were generated, so the observed misattribution rates do not estimate the risk of assigning natural sequences to a generator.

#### External validity

The external analysis was retrospective. Results for some cohorts were available when we selected the ESM-C 6B detector trained on the expanded natural set. Several design pipelines used generators represented in detector training, including ProteinMPNN. The pooled detection rate therefore cannot predict performance on entirely new generators. In predominantly natural collections, even a low false-positive rate can leave many natural sequences among the positive calls.

## Supplementary methods

### Generator versions and principal inference parameters

#### Sequence generation (13 models)

Autoregressive sequence models retained their native vocabularies, input formats and termination symbols. Under the historical policy, ProGen3-1B ^31^ used temperature 1, top-p 0.95, repetition penalty 1.2 and at most 4,096 new tokens. ZymCTRL ^32^ used temperature 1, top-k 9, repetition penalty 1.2 and maximum length 1,024. RITA-xl ^33^ used temperature 1, top-k 950, repetition penalty 1.2 and maximum length 1,024.

ProtMamba-107M ^34^ used temperature 1, top-k 3 and one homologous context sequence. PoET ^35^, PoET-2^36^ and Prot-xLSTM-102M ^37^ used temperature 1, top-k 10, top-p 0.95 and a maximum length or new-token budget of 1,024. ProFam-1^38^ used top-p 0.95, an 8,192-token limit, an accepted length range of 0.5–1.2 times the conditioning length, at most five retries and a repeat guard, without a separate temperature setting.

For these autoregressive models, the revised policy fixed applicable categorical sampling at temperature 1 and disabled additional probability truncation, repetition penalties, output-length-ratio filtering, retries and repeat-triggered early termination, retaining native context and termination semantics.

DPLM-650M ^11^ used 500 generation steps. Its revised policy used unit-scale Gumbel noise, disabled additional repetition correction and replaced confidence-ranked position selection with uniform selection. EvoDiff-OA-DM-38M ^39^ and EvoDiff-D3PM-BLOSUM-38M ^39^ retained their native order-agnostic autoregressive and 500-step BLOSUM diffusion procedures, respectively.

Historical DSM-650^10^ used temperature 0.7, a step count derived from length divided by ten, random remasking and safe mode. The revised policy used temperature 1 and random remasking without additional X suppression or forced remasking. ProteoGAN ^40^ retained a standard-normal latent draw, 50 Gene Ontology (GO) conditions and native per-position maximum-probability and padding decoding, with no additional categorical temperature.

#### Joint sequence–structure generation (5 models)

The 500-step historical temperature schedules of DPLM-2-650M ^41^ and DPLM-2-Bit-650M ^42^ were 2.0 to 0.1 and 1.1 to 0.1, respectively. Their revised policies used constant temperature 1 and uniform position selection while retaining joint sequence–structure trajectories. ESM3-open-small ^43^ retained 64 steps, replacing its historical annealing with constant temperature 1.

PLAID-100M ^44^ retained 500 DDIM steps and conditioning scale 1. The revised policy used categorical readout at temperature 1 and disabled denoising clipping. Multiflow ^45^ retained 500 steps. Its revised policy used sequence temperature 1, disabled purity-driven selection and additional remasking noise, and sampled categorically from the full output head at the final step.

#### Backbone-conditioned design (12 models)

Historical temperatures were 0.5 for ProteinMPNN ^46^ (v48_020), SolubleMPNN ^22^ (v48_020), LigandMPNN ^47^ (v32_010_25) and ESM-IF1^48^, and 0.1 for GVP-GNN ^49^. Their revised policies used temperature 1 without additional residue exclusions.

Frame2seq ^50^ retained its native three-checkpoint ensemble, temperature 1 and freedom to redesign all positions. PiFold ^51^ changed from maximum-probability readout to temperature-1 sampling over 20 classes. UniIF ^52^ changed from temperature-1 beam search of width three with the top-ranked output to a single categorical sample.

Historical FAMPNN-0.3Å ^53^ used temperature 0.1, 100 sequence steps and 50 side-chain steps. The revised policy used temperature 1 without the additional confidence threshold or final repacking, retaining joint trajectories. BoltzIF ^54^ retained its native inverse-folding workflow, using temperature 1 without additional residue restrictions in the revised policy.

Historical CARBonAra ^55^ used imprint ratio 0.5 and sampling. The revised procedure sampled its initial native ConfidenceMap-calibrated distribution without imprint iterations or final maximum-probability readout. CarbonDesign ^56^ changed from its historical temperature-0 native procedure to five fixed rounds of random-order conditional updates at temperature 1.

Checkpoints, adapters and parameter bindings were retained in the frozen model-specific configurations.

### Misattribution ranks, within-task comparisons and clustering stability

#### Ranking and averaging

We ranked detectors by unrounded AUROC in Fig. 3a. Each test generator had a unique most frequent incorrect source and no ties among the 29 detector AUROCs. For rank correlations, we assigned average ranks to values tied at 12 decimal places and omitted estimates when either variable was constant. Each backbone-conditioned, sequence and joint generator had 11, 12 and 4 within-task partners and 18, 17 and 25 across-task partners, respectively. The last column of Supplementary Table S2 counts generators with higher mean bidirectional AUROC within their task out of all generators in that task.

#### Post hoc comparisons

Comparisons could share generators, test samples and natural references. Detector selection by misattribution and both descriptive cut-offs of 0.95 were post hoc. The attribution analysis selected pairs with a mean attribution AUROC below 0.95 across directions. The transfer analysis required detection AUROC above 0.95 in each direction.

#### Clustering

We performed average-linkage hierarchical clustering using one minus the mean of the two directed detection AUROCs as the distance between generators. For length balancing, we weighted non-empty length strata equally and then relationship groups equally within strata, separately for natural sequences and each generator. The adjusted Rand index ^57^ measured agreement between partitions beyond chance, with 1 indicating perfect agreement. Holding the detectors and natural references fixed, we drew 2,000 Poisson bootstrap samples of related groups of generated test sequences and reconstructed the tree for each sample. A branch recurred only if its exact set of members formed a complete subtree.

### Sequence pairing and training controls

#### Eligibility

Within each split, we retained sequences of 80–500 canonical residues with all 20 scalar features measurable. Only length and ten properties entered matching. For each source, we ordered sequences by full-sequence hash, removed exact duplicates and retained one representative per sampling group in training and validation and per relationship group in testing. Test representatives excluded exact matches to training, validation or calibration sequences. The natural test set yielded 6,468 eligible representatives.

#### Pair selection

Within each generator, we first maximized the number of eligible one-to-one matches and then minimized the sum of pairwise distances. For each pair, we summed the squared differences in log length and the ten properties after dividing each difference by its tolerance. We allowed a log-length difference of at most log(1.10) and a difference of at most 0.75 sample standard deviations for each property (0.50 in the stricter analysis). We estimated these standard deviations from eligible natural representatives in each split. For length-only matching, we kept the generated sequences selected by joint matching and minimized the sum of squared log-length differences. Each condition allowed reuse of natural representatives across generators. We linked the relationship groups of each generated sequence and its two natural references, requiring at least 50 pairs and 20 connected components per test generator. We fixed the pairings before examining detection scores.

#### Training controls

In each fold, non-held-out sources needed at least ten training pairs and three validation pairs to enter refitting. The five folds included 28,170–31,586 training pairs and 11,819–12,416 distinct natural training sequences each. We permuted natural training sequences once within exact lengths (seed 20261216), allowing unchanged assignments. Each occurrence of a given sequence received the same replacement across generators, preserving pair lengths and reuse counts. We fitted gradient-boosted trees for 120 iterations with a learning rate of 0.08, up to 15 leaves per tree, at least 60 observations per leaf and a quadratic penalty of 1. We retained the logistic regression settings for the 440-feature classifier. Both groups shared validation and test pairs. We conducted no statistical equivalence test.

### Experimental endpoints and sequence identity in external studies

#### Endpoints and counting

Within a study, each design contributed once even if it met several experimental criteria. We analysed binding confirmed by both laboratories and expression confirmed by immunoblotting as subsets of their respective study cohorts. For Kosonocky et al., we evaluated 80-residue design domains labelled Up in the cell proliferation screen. A cellular response alone cannot establish binding by the isolated domain.

#### Sequence versions

We used full deposited crystal constructs for one design from Frank et al., five from Goverde et al. and one each from Kim et al., Pretorius et al. and Zhang et al. Only one of the five thermostable designs from Pretorius et al. contributed to these nine constructs. We used the five identically named sequences in the supplementary tables of Goverde et al. and the original A_1_1 design of Pretorius et al. only for version checks. For B10 from Zhang et al., we counted only structure 9KGY. We scored the crystallographically characterized Chroma design using its original design sequence. Exact sequence checks cannot exclude homology or exposure during pretraining.

#### Control sources

Natural controls for the nine crystal constructs came from other studies and were matched by experimental method, broad structural class and length. Natural enzyme controls came from the corresponding experimental groups in the same studies. We excluded two additional Chroma assay references from the 81 natural controls.

## Supplementary figures

**Figure S1.**
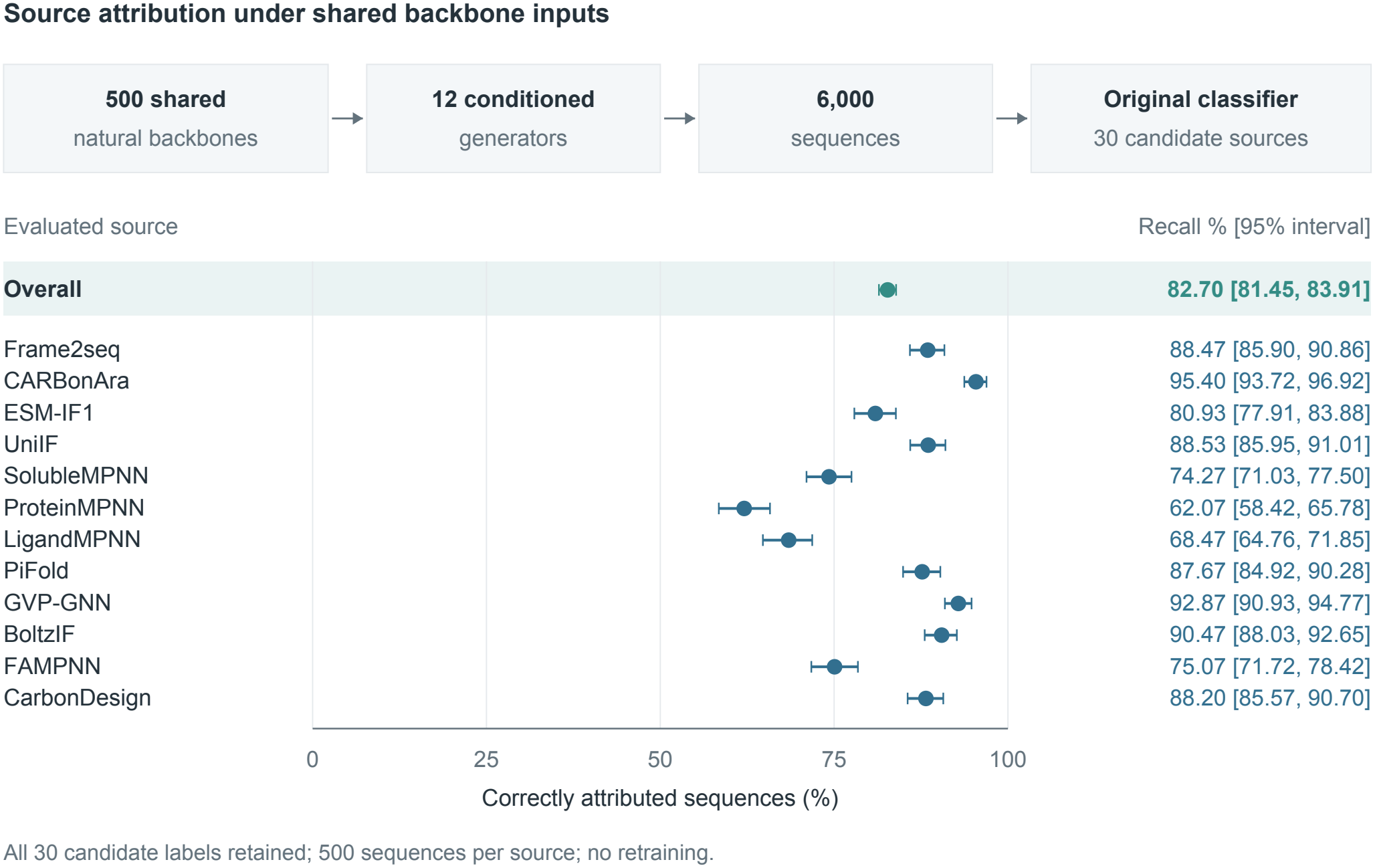
Source attribution with shared natural backbones. Each of the 12 generators in Fig. 2b produced one sequence for each of the same 500 backbones. The original classifier using ESM-C 6B representations retained all 30 labels without retraining. Points show recall, the fraction of outputs correctly attributed to each source, averaged over three training seeds. Overall gives the equally weighted mean across sources (82.70%). Bars and brackets show 95% intervals from 2,000 Poisson bootstrap replicates with classifiers fixed. Each backbone received the same weight across sources within a replicate.

**Figure S2.**
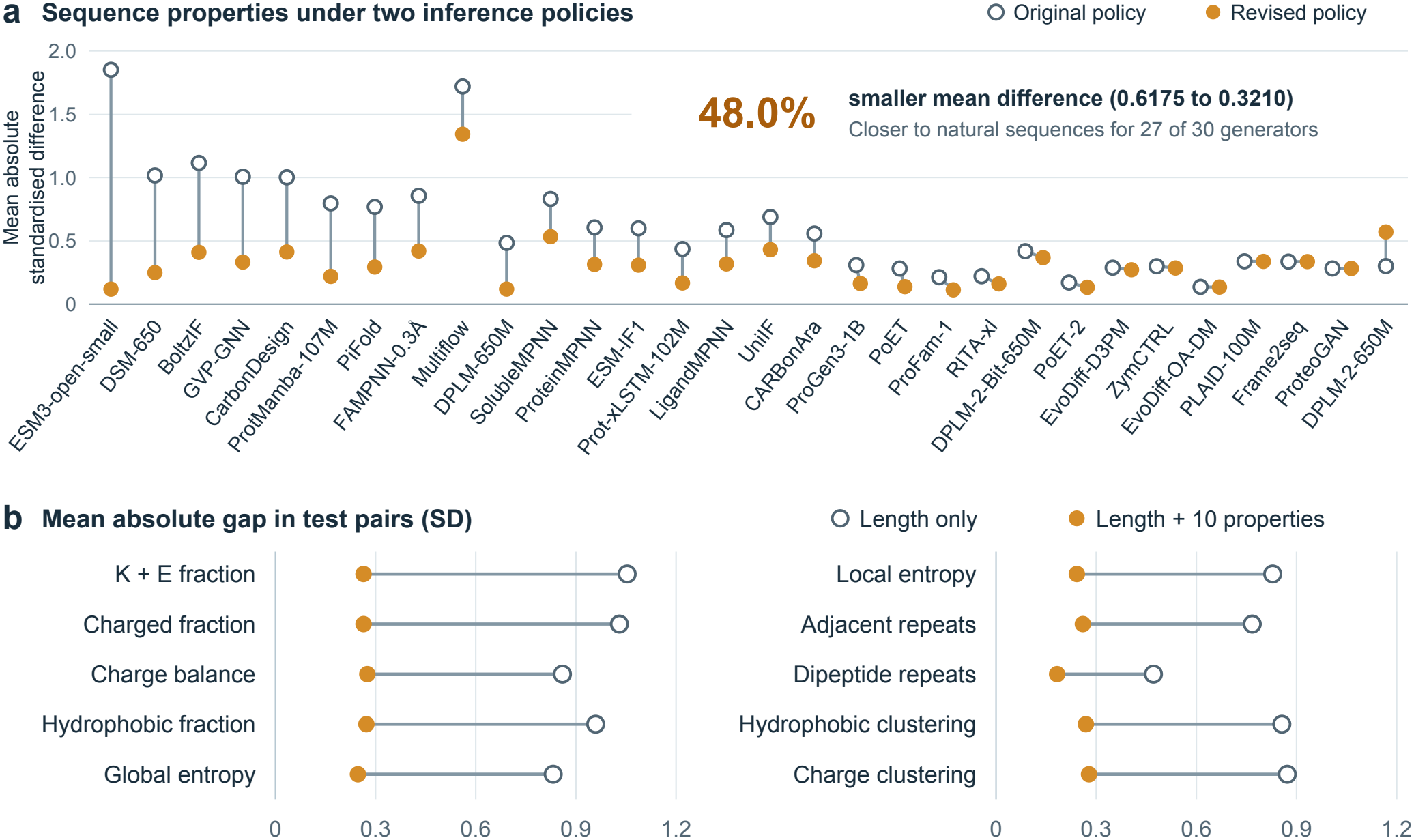
Differences from natural sequences by generator and residual gaps in each property after joint matching. **a**, Generators follow Fig. 4a, ordered by decreasing difference between original (open) and revised (orange) values. We weighted natural sequences to match the generated length distribution. For each property, we divided the absolute difference in weighted means by the square root of the mean of the two weighted variances. Points average the ten properties equally. **b**, For the same 7,984 generated sequences in Fig. 4c, we matched natural references on length alone (open) or jointly on length and all ten properties (orange). Rows show individual properties for those pairs. We scaled each absolute gap by the sample standard deviation (SD) of that property among 6,468 eligible natural test representatives, then averaged over pairs within generators and equally across 29 generators. K and E denote lysine and glutamate, respectively.

**Figure S3.**
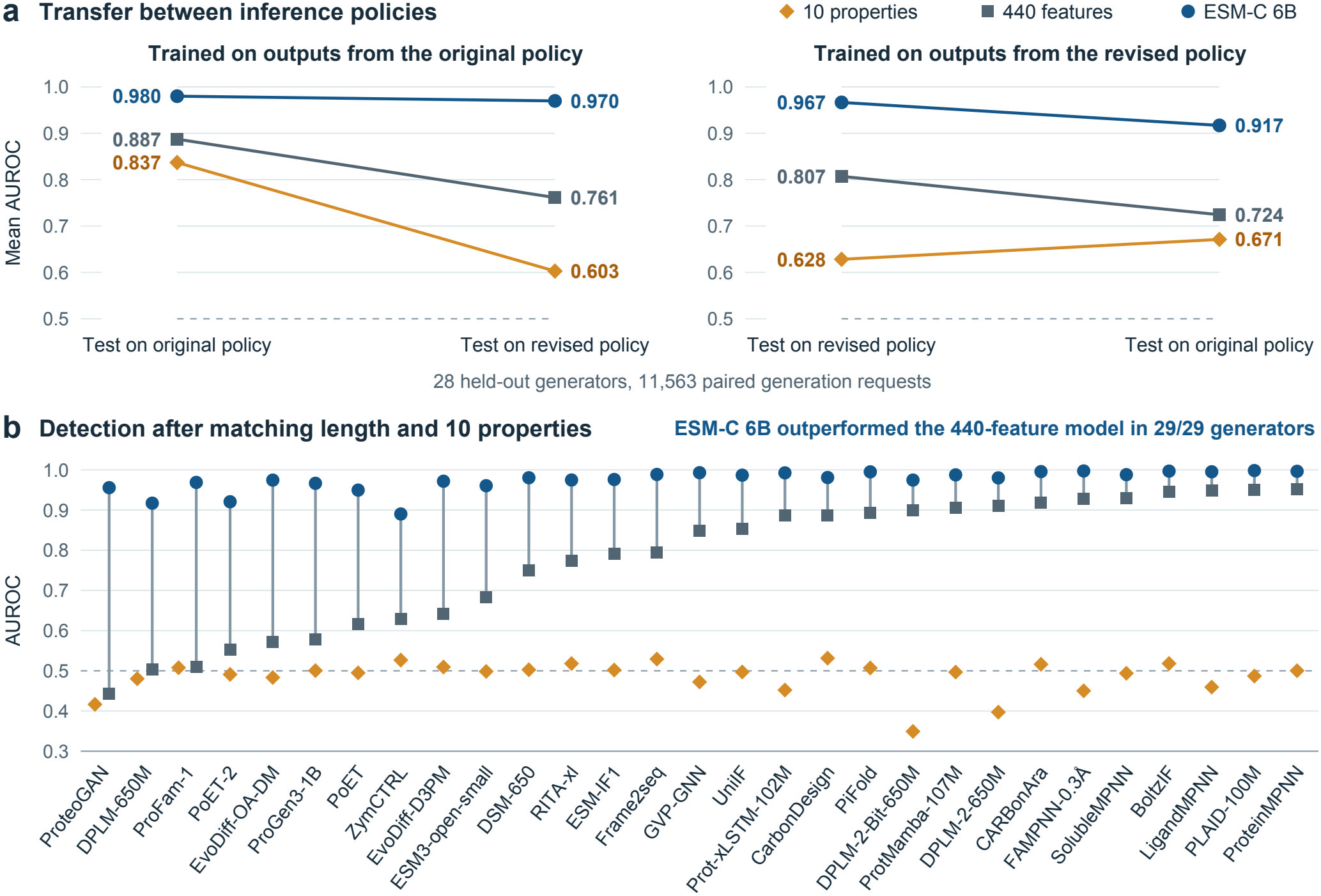
Cross-policy detection in both directions and performance by generator after joint matching. Blue circles denote ESM-C 6B, grey squares logistic regression with 440 features and orange diamonds additive logistic regression with ten properties. Dashed lines mark chance ranking (AUROC of 0.5). **a**, Models trained under the original (left) or revised (right) policy remained fixed. Lines run from testing under the training policy to testing under the other policy. All methods used outputs from the same 11,563 requests under both policies. Means weight the 28 held-out generators equally. The left plot includes both curves from Fig. 4b. **b**, Results for the 7,984 generated–natural pairs jointly matched on length and ten properties in Fig. 4c. The 29 held-out generators are ordered by increasing AUROC of the 440-feature classifier. Vertical lines connect its AUROC to that of ESM-C 6B for each generator.

